# Development, Physicochemical Characterization of Ocimum tenuiflorum Leaves Extract-Alginate-Gelatin hydrogels and its antimicrobial activity

**DOI:** 10.64898/2026.12.01.770443

**Authors:** Sushanta Kumar Barik, Pratap Ghume, Darshan Apsingekar, Renuka Sagar, Harshita Jadhav, Akanksha Narwade

## Abstract

Ocimum Tenuiflorum, commonly known as holy basil, is a medicinal plant long valued for its therapeutic properties. It contains bioactive compounds like eugenol, rosmarinic acid, flavonoids, and various phenolic compounds, which together give it well-documented antimicrobial, antioxidant, and anti-inflammatory effects. This study sets out to develop and characterize an alginate–gelatin hydrogel loaded with Ocimum tenuiflorum leaves extract, aimed at treating skin and soft tissue infections. The hydrogel was prepared by ionic crosslinking using calcium chloride. Once developed, its physicochemical properties will be evaluated, including swelling behavior, surface pH, gel fraction, moisture content, biodegradation, and water uptake capacity. Structural characterization was performed using FTIR spectroscopy. To assess how well the hydrogel performs against infection-causing organisms, its antimicrobial activity was tested against Staphylococcus aureus using the agar well diffusion method. Overall, this study hopes to shed light on how Ocimum tenuiflorum-loaded natural hydrogels could serve as a biocompatible, antimicrobial option for wound dressings in managing skin and soft tissue infections.

This study investigated the feasibility of using Tulsi leaf extract as a plant-derived antimicrobial agent in an alginate–gelatin hydrogel. The findings from the evaluation may contribute to further research on natural polymer-based hydrogels and their potential pharmaceutical and biomedical applications.

## Introduction

Ocimum tenuiflorum commonly known as holy basil or Tulsi, is an important medicinal plant belonging to the family Lamiaceae. It has been used for centuries in traditional ayurvedic medicine for the treatment of various infectious and inflammatory diseases. The plant is rich in biologically active compounds such as eugenol, rosmarinic acid, ursolic acid, β-caryophyllene, flavonoids, tannins, and other phenolic compounds. These phytochemicals are responsible for its broad range of pharmacological properties, including antimicrobial, antioxidant, anti-inflammatory, immunomodulatory, analgesic, and wound-healing activities. (Bhattarai et al., 2024). Because of these therapeutic properties, O. tenuiflorum has gained significant attention as a natural source for developing herbal wound care formulations. Several laboratory studies have demonstrated that extracts of Ocimum tenuiflorum possess strong antimicrobial activity against both Gram-positive and Gram-negative bacteria (Yamani et al., 2016). In particular, ethanolic extracts of Tulsi have shown effective inhibition of several pathogenic microorganisms responsible for skin and wound infections. These findings suggest that Tulsi extract can serve as a promising natural antimicrobial agent and may be effectively incorporated into hydrogel-based drug delivery systems for localized treatment of infected wounds. (Agarwal and Nagesh, 2010). Hydrogels provide excellent biocompatibility, maintain a moist wound environment, promote tissue regeneration, and reduce bacterial infections through controlled release of antimicrobial agents. The natural antimicrobial hydrogels used in biomedicine (Jia et al., 2023). Natural polymer-based hydrogels possess high biocompatibility, biodegradability, and effective antimicrobial activity, making them suitable for wound healing and drug delivery applications (Kapusta et al. 2023).

(Liu et al. 2022) described the preparation methods, antibacterial mechanisms and biomedical uses of antibacterial hydrogels. The authors concluded that hydrogels can effectively absorb wound exudates, promote healing, and minimize secondary infections. The review emphasized the use of smart hydrogels, nanoparticles, and plant-derived antimicrobial agents to improve antibacterial activity and accelerate wound healing. Hydrogel dressings provide sustained drug release, reduce bacterial colonization and improve tissue regeneration compared with conventional dressings (Yousefian et al., 2023).

(Maluwa et al. 2026) systematically reviewed the ethnobotany, phytochemistry, and pharmacological activities of Ocimum species. The authors concluded that Ocimum tenuiflorum possesses significant antimicrobial, antioxidant, anti-inflammatory, and wound-healing properties because of its rich phytochemical composition. Hydrogels are among the most effective dressings because of their high-water content, oxygen permeability, biocompatibility, and ability to deliver therapeutic agents directly to the wound site (Boateng et al. 2015). Pathak and Mazumder (2024) reviewed the role of medicinal plants in wound healing and reported that herbal formulations containing phenolic compounds and flavonoids accelerate tissue repair through antimicrobial and antioxidant effects.

This study aimed to develop and characterize an *Ocimum tenuiflorum* extract-loaded alginate–gelatin hydrogel and to evaluate its antibacterial activity against *Staphylococcus aureus* for potential wound-dressing use.

## Materials and Methods

Collection of Plant Material: Fresh leaves of Ocimum tenuiflorum were collected from healthy plants and authenticated by a botanist.

### Preparation of Plant Extract

The collected leaves were washed thoroughly with distilled water, shade-dried for 5–7 days, and ground into a fine powder. Approximately 20 g of powdered leaves were extracted with 200 mL of 70% ethanol by the maceration method for 24–48 hours. The extract will be filtered through Whatman No. 1 filter paper and concentrated. The concentrated extract will be stored at 4°C until further use.

### Preparation of Alginate–Gelatin Hydrogel

Sodium alginate (2% w/v) and gelatin (5% w/v) were dissolved separately in distilled water with continuous stirring [at 50 °C] and mixed in a [2: 1] ratio to obtain a homogeneous solution. The extract was added at 2%, 5% and 10% (w/v) to give F1, F2 and F3, respectively. The blank contained no extract. The formulations were crosslinked with 0.5% (w/v) CaCl□ for 30 min and dried.

### Physicochemical Characterization

Surface pH was measured. Swelling index was calculated as (Ws − Wd)/Wd × 100, where Ws and Wd are the swollen and dry weights. Gel fraction was calculated as (Wf/Wi) × 100, moisture content as [(Wi − Wd)/Wi × 100], and biodegradation as % weight loss after 7 days in [medium, temperature]. FTIR spectra were recorded on a Shimadzu spectrophotometer (ATR) over 4000–400 cm^−1^ resolution.

### Antimicrobial Evaluation

The antimicrobial activity of the hydrogel was evaluated against Skin and Soft Tissue Infection (SSTI) pathogens, including Staphylococcus aureus using the agar well diffusion method. The zone of inhibition (mm) will be measured and compared with the control hydrogel.

**(Fig : 1).**
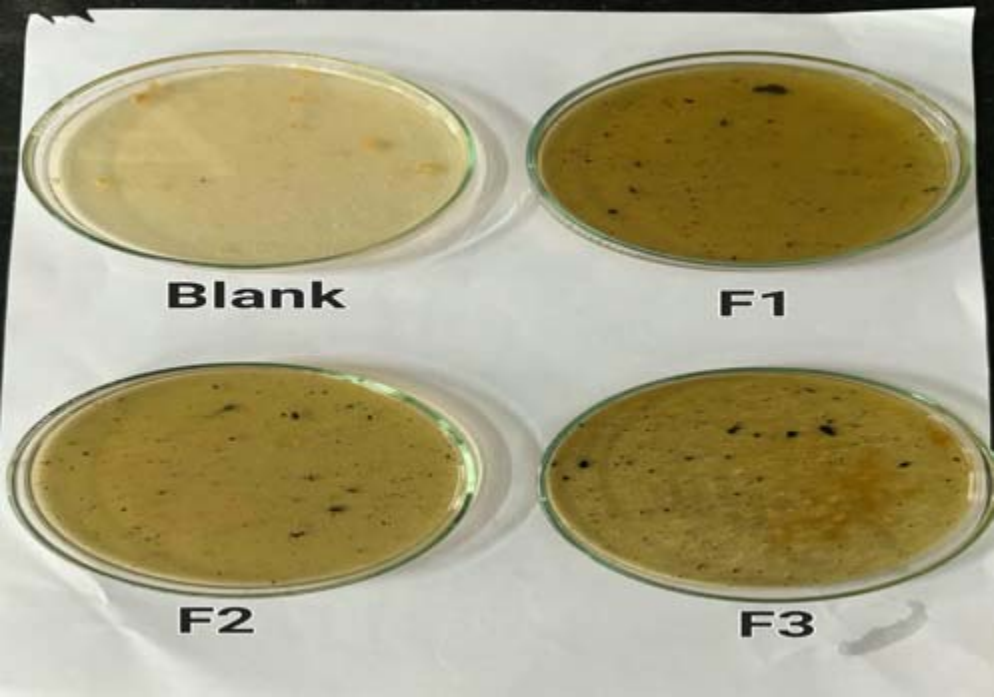

## Results

The prepared alginate–gelatin hydrogels incorporated with Ocimum tenuiflorum (Tulsi) extract exhibited variations in colour, texture, and surface appearance across formulations F1, F2, and F3 compared with the blank hydrogel. The formulations showed a yellowish to olive-brown appearance, with visible particles distributed across the hydrogel surface.

### 2. Physicochemical Characterization

(Physicochemical parameters, including surface pH, swelling index, water uptake, moisture content, gel fraction, and biodegradation, were selected for further evaluation to assess the suitability of the developed hydrogels for potential wound-care applications).

### 3. FTIR Analysis

#### 1. FTIR Analysis of Blank Hydrogel

**Fig : 2.**
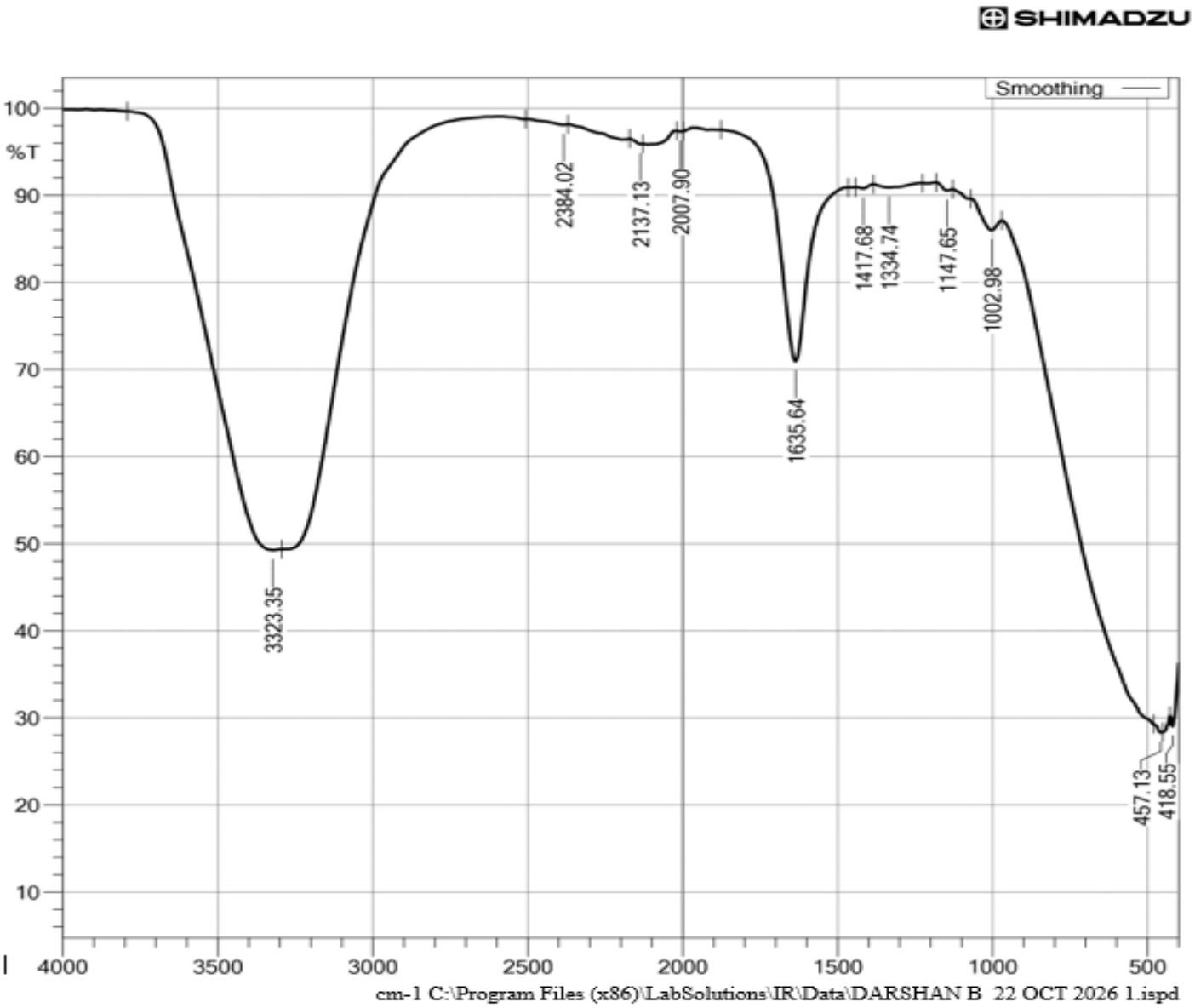

The FTIR spectrum of the blank alginate–gelatin hydrogel showed characteristic absorption bands at 3323.35, 1635.64, 1417.68, 1147.65, and 1002.98 cm^−1^. The broad band around 3323.35 cm^−1^ may correspond to O–H and N–H stretching vibrations, indicating hydroxyl and amino groups in the polymer matrix. The band at 1635.64 cm^−1^ may be associated with amide I vibrations of gelatin, while the bands around 1417.68, 1147.65, and 1002.98 cm^−1^ may be related to carboxylate and C–O vibrations of the polymer components. These functional groups are consistent with the chemical structure of an alginate–gelatin matrix.

#### 2. FTIR Analysis of F3 Hydrog

**Fig : 3.**
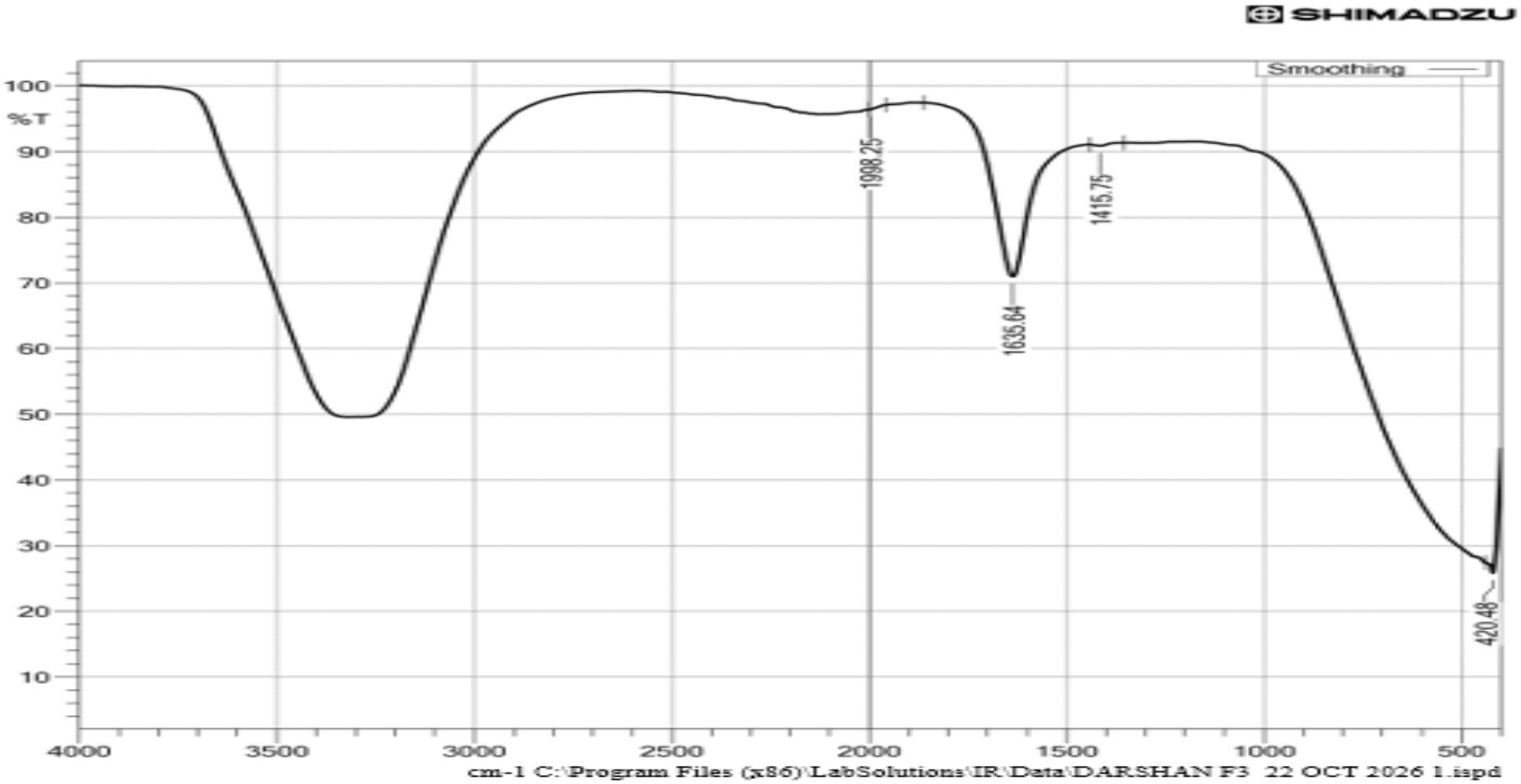

The FTIR spectrum of F3, containing Ocimum tenuiflorum (Tulsi) extract, showed absorption bands at 1998.25, 1635.64, 1415.75, and 420.48 cm^−1^. The band at 1635.64 cm^−1^ may be associated with amide or other overlapping vibrations in the hydrogel matrix, while the band around 1415.75 cm^−1^ may correspond to carboxylate-related vibrations. The additional spectral features may reflect contributions from the extract or the polymer matrix. Differences between the F3 and blank spectra indicate the presence of extract constituents and possible interactions with the polymer matrix.

### 4. Antimicrobial Evaluation

Antibacterial activity against *Staphylococcus aureus* was assessed by the agar well diffusion method. The blank alginate-gelatin hydrogel showed no inhibition zone, so the matrix itself is not antibacterial (Figure 4). All extract-loaded hydrogels, however, formed clear inhibition zones (Figure 5), which grew with extract concentration: about 26 mm for F1 (2%), 29 mm for F2 (5%), and 30 mm for F3 (10%), including the well diameter (Table 2). This suggests the activity comes from the Tulsi extract and is concentration-dependent, possibly through phenolic compounds such as eugenol and rosmarinic acid, which are known to damage bacterial cell membranes.

**Table : 1.**

| **Sr. No.** | **Parameter** | **Blank** | **F1** | **F2** | **F3** |
|---|---|---|---|---|---|
| 1 | Visual appearance | Pale cream, uniform | Olive-brown | Yellowish-brown | Yellowish-brown, slightly irregular |
| 2 | Surface pH | 6.5 | 6.2 | 6.0 | 5.8 |
| 3 | Swelling index (%) | 200-250 | 280-300 | 300-350 | 400-420 |
| 4 | Water uptake (%) | 250 | 300 | 350 | 400 |
| 5 | Moisture content (%) | 85 | 82 | 80 | 78 |
| 6 | Gel fraction (%) | 75 | 78 | 82 | 85 |
| 7 | Biodegradation after 7 days (%) | 30-35 | 35-40 | 45-50 | 50-70 |

**Table : 2.**

| **Sample Tulsi Extrated in (%)** | **Zone of inhibition (mm)** | **Observation** |
|---|---|---|
| Blank hydrogel | 0 | Microbial growth up to the edge; colonies ≈ 11-12 mm |
| F1 (2%) | ≈ 26 | Clear zone |
| F2 (5%) | ≈ 29 | Clear zone |
| F3 (10%) | ≈ 30 | Clear zone |

**Fig : 4.**
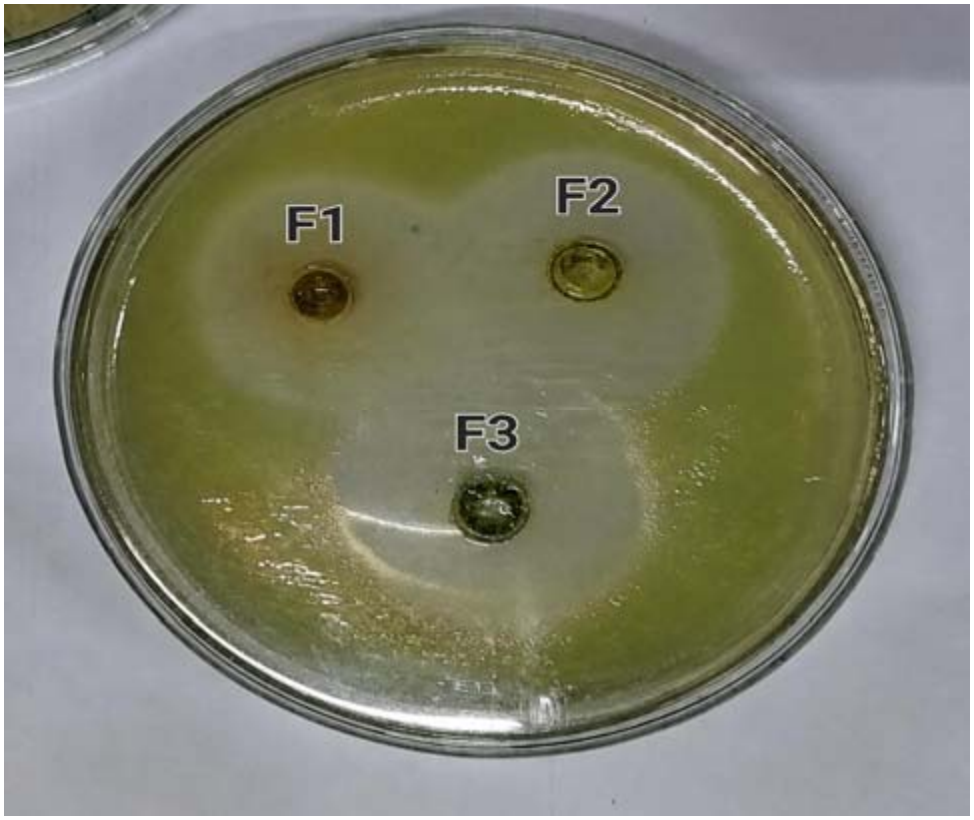
Blank Hydrogel

**Fig : 5.**
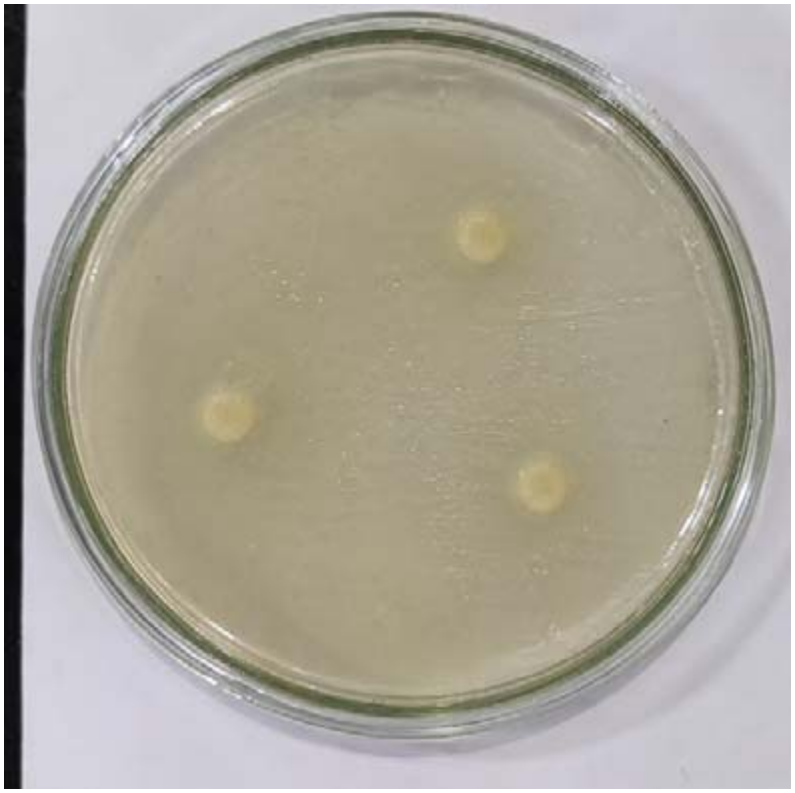
Tulsi Extracted Hydrogel

## Discussion

The chemical components present in the leaves of Ocimum species have pharmacological benefits (Shahrajabian et al., 2020). The physical appearance of the hydrogels prepared from Tulsi (Ocimum tenuiflorum) leaves was studied. The textural, homogeneous and physical characteristics of the formulation were observed. The differences in the physical appearance of hydrogel prepared from leaves could be due to differences in the natural components of Tulsi leaves and their interaction with water. This is considered as a primary parameter for quality assessment. The colour of the prepared hydrogels from leaves was studied. The colour of hydrogel prepared and leaves may vary according to the natural components and pigments in Tulsi leaves. This is a primary parameter to understand the physical properties of the formulation and can be used to observe changes during storage. This will help to understand the initial odour of the formulations and also help to understand and observe any apparent changes during storage. pH sensitive hydrogels of the Ocimum basilicum has the wound dressing and drug delivery applications (Hosseini et al., 2020). The pH of the hydrogels prepared from leaves was studied. pH is an important physio-chemical parameter which will determine the acidity/alkalinity of the formulation. The pH of both hydrogels was noted. This will help to compare the two formulations and understand if the pH of both formulations is suitable for the purpose. The swelling index of the hydrogels prepared from leaves of Tulsi was studied. This depends on the nature of the gelling agents present in the formulation. The swelling index was calculated as (Ws − Wd)/Wd × 100, where Ws is the weight of the swollen hydrogel and Wd is the initial dry weight.The prepared formulations (F1, F2, and F3) exhibited variations in colour and surface appearance compared with the blank hydrogel. The yellowish to olive-brown colour and visible particles in the extract-containing formulations were consistent with the incorporation of plant material. However, further assessment is required to determine the uniformity and physical stability of the formulations. FTIR analysis was performed to compare the blank hydrogel with F3 containing Tulsi extract. The blank hydrogel exhibited absorption bands at 3323.35, 1635.64, 1417.68, 1147.65, and 1002.98 cm^−1^. These bands may be associated with hydroxyl, amino, amide, carboxylate, and C–O functional groups present in the polymer components. In comparison, F3 showed absorption bands at 1998.25, 1635.64, 1415.75, and 420.48 cm^−1^. The similarities and differences between the spectra may reflect the chemical composition of the formulations and possible interactions between the polymer matrix and the plant extract. Further peak assignment and comparison with reference spectra are necessary to establish these interactions conclusively. Hydrogels are essential biomaterials like human soft tissue extracellular matrix and tissue repair properties. In skin wound repair, hydrogels have the antibacterial functions especially suitable for dressing application (Jia et al., 2023). The antimicrobial activity of the prepared formulations was also investigated against Staphylococcus aureus using an agar-based assay. The plate images showed the placement of F1, F2, and F3 samples on the test medium. The extract-loaded hydrogels produced clear inhibition zones against *S. aureus*, whereas the blank hydrogel did not, indicating that the antibacterial activity arises from the incorporated extract. Alginate composite films were physically and chemically characterized for the purpose of wound dressing and controlled drug release (Rezvanian et al., 2016). Alginate and gelatin were selected as hydrogel-forming materials because of their potential to provide a hydrated, biocompatible matrix for wound-dressing applications. The incorporation of Tulsi extract introduces plant-derived compounds that may contribute to the biological properties of the formulation. Alginate and gelatin provide a hydrated, biocompatible matrix, and the Tulsi extract adds phenolic compounds that may contribute to antibacterial activity.

## Conclusion

The Tulsi extract-loaded alginate–gelatin hydrogels showed suitable physicochemical properties and concentration-dependent antibacterial activity against *Staphylococcus aureus*, with the highest activity in F3 (10%). These findings support their potential as a natural wound dressing. Further studies on stability, cytocompatibility and in vivo wound healing are needed.

## Acknowledgement

The authors thank the Institute of Biosciences and Technology, MGM University, Chhatrapati Sambhaji Nagar, Maharashtra, India, for providing the laboratory facilities and support needed to carry out this work. We are grateful to Institute Of Bioscience and Technalogy, for authenticating the plant material, and to BAMU Unversity,Aurangabad, for help with FTIR analysis. We also thank the laboratory staff for their technical assistance.

